# Photoreductive triggering of saccharide binding to a Lytic Polysaccharide Monooxygenase

**DOI:** 10.64898/2026.11.29.769958

**Authors:** Christos Kosinas, Zhiyu Huang, Jie Nan, Leila Lo Leggio

**Affiliations:** Department of Chemistry, University of Copenhagen, Universitetsparken 5, DK-2100, Denmark; MAX IV Laboratory, Fotongatan 2, 224 84 Lund, Sweden

**Keywords:** LPMOs, photo reduction, Cu states, substrate binding, X-ray crystallography

## Abstract

Cu(I) state-dependent saccharide binding of the model *Ls*AA9A LPMO is visualized for the first time *in crystallo*, showing increasing occupancy of the saccharide as the Cu(II) is photoreduced to Cu(I) by the X-ray beam, while high occupancy is achieved at very low X-ray doses if a chemical reductant is added. The study indicates that previous crystallographic LPMO-Cu(II)-saccharide complexes were stabilized by several factors, including cryo-temperatures and chloride ions. Displacement of the axial copper-coordinated water in the Cu(I) state is pinpointed as the major driver of increased affinity, while subtle yet significant structural changes at and around the copper site upon reduction prepare the site for binding and catalysis.

---

Lytic polysaccharide monooxygenases (LPMOs) are widely used in second-generation bioethanol production^1–4^ and have more recently been associated with pathogen biology and virulence^5–7^. LPMOs are classified as auxiliary activities (AAs) AA9-AA11 and AA13-AA17^8,9^ in the carbohydrate active enzymes (CAZy) database and catalyze several reactions. Despite their name (monooxygenases) they are able to cleave glycosidic bonds oxidatively using H_2_O_2_ as co-substrate (peroxygenase reaction) which is likely to be the reaction of prominent biological significance^4,10– 12^. LPMOs can also generate H_2_O_2_ from O_2_^13^ . In their active site a single copper ion is coordinated by the so-called histidine brace^10,14–17^ (Figure 1). Catalysis by LPMOs requires reduction of the active-site copper from the resting Cu(II) state to Cu(I), often referred to as the priming reduction^18–20^, *in vitro* usually achieved by reductants such as ascorbate (Asc). Furthermore, studies^21–23^ have suggested that several LPMOs in the AA9 family have higher affinity for their (poly)saccharide substrates in the Cu(I) state, such as it is generally accepted that the saccharide binding to the Cu(I) state occurs prior to the oxidative cleavage (Figure 1).

**Figure 1.**
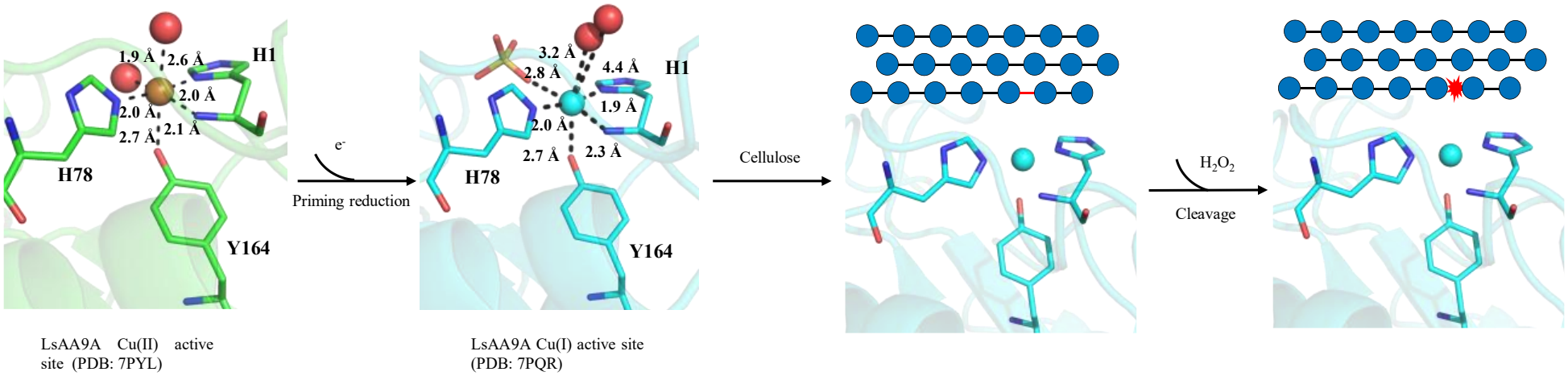
Overview of the catalytic mechanism of LPMOs. The *Ls*AA9A active site in the Cu(II) state is shown in green (PDB ID: 7PYL), whereas the Cu(I) state is shown in cyan (PDB ID: 7PQR).

AA9 family LPMOs that can cleave soluble substrates have proven useful model systems but despite many high-resolution crystal structures, few have saccharides bound to the active site, due to the substrate-binding surface often being involved in crystal packing^24–26^. One exception is *Ls*AA9A from *Lentinus similis* for which crystal structures of substrate complexes were obtained first in 2016^24,27^. Aside from the specific serendipity of the crystal contacts, successful saccharide binding was partly attributed to a mother liquor with high concentration of NaCl, later shown to be an inhibitor, with concentrations above 200 mM enhancing saccharide binding while reducing catalytic cleavage^24,28^. Cryo-temperature crystal structures of LsAA9A were determined with a variety of saccharide ligands, including in the supposedly low affinity Cu(II) state^24,27,29,30^. In contrast, our subsequent effort in obtaining comparable structures at room temperature and low chloride ion concentrations (to avoid inhibition) experienced several failures, leading us to hypothesize that high chloride concentration in the reservoir solution and/or the cryo temperature stabilize the complex. Furthermore, the major structural consequence of the Cu(II) to Cu(I) transition was identified as loss/distancing of the Cu axial and equatorial water ligands (Figure 1), with additional smaller but likely significant geometry changes^30,31^ . However, structural evidence for the enhanced Cu(I)-state saccharide binding seen biochemically^21–23^ is still lacking. Since cryo-temperatures can obscure functional dynamics^32^, we reasoned that at room temperature, where the ligand was free to bind, X-ray-induced photoreduction of Cu(II) to Cu(I) would increase saccharide occupancy. Guided by preliminary observations and our previous extensive studies of photo- and chemical reduction^30,31^, we devised the following experiments.

Recombinant *Ls*AA9A transferred to a low chloride buffer (25 mM sodium acetate pH 5.5, 20 mM NaCl) was used to produce crystals as previously described and further detailed in the Supporting Information^31^. Crystals were then exposed to five conditions: 1) 10 mM Ascorbic acid (Asc, used for chemical reduction of Cu(II)) and 0.5 M cellotriose (Cell3) at anaerobic conditions (*Ls*AA9A_Asc_Cell3_anaerobic), 2) 10 mM Asc at anaerobic conditions (*Ls*AA9A_Asc_anaerobic), 3) 0.5 M Cell3 (*Ls*AA9A_Cell3), 4) 10 mM Asc and 0.5 M Cell3 (*Ls*AA9A_Asc_Cell3), 5) 0.2 M NaCl and 0.5 M Cell3 (*Ls*AA9A_NaCl_Cell3). Room-temperature diffraction data were collected with a top-hat beam at MicroMAX (MAX IV) from several crystals per condition, or one crystal for each anaerobic condition (Figure 2; Supporting Information). Aerobic datasets were integrated initially to produce datasets representing cumulative absorbed doses of approximately 33, 100, 167, 233, 300, 366, and 433 kGy, while for the two anaerobic datasets the doses were 5, 16, 27, 38, 49, 59, and 70 kGy. Merged datasets over each bin were used for structure refinement and electron density maps calculations.

**Figure 2.**
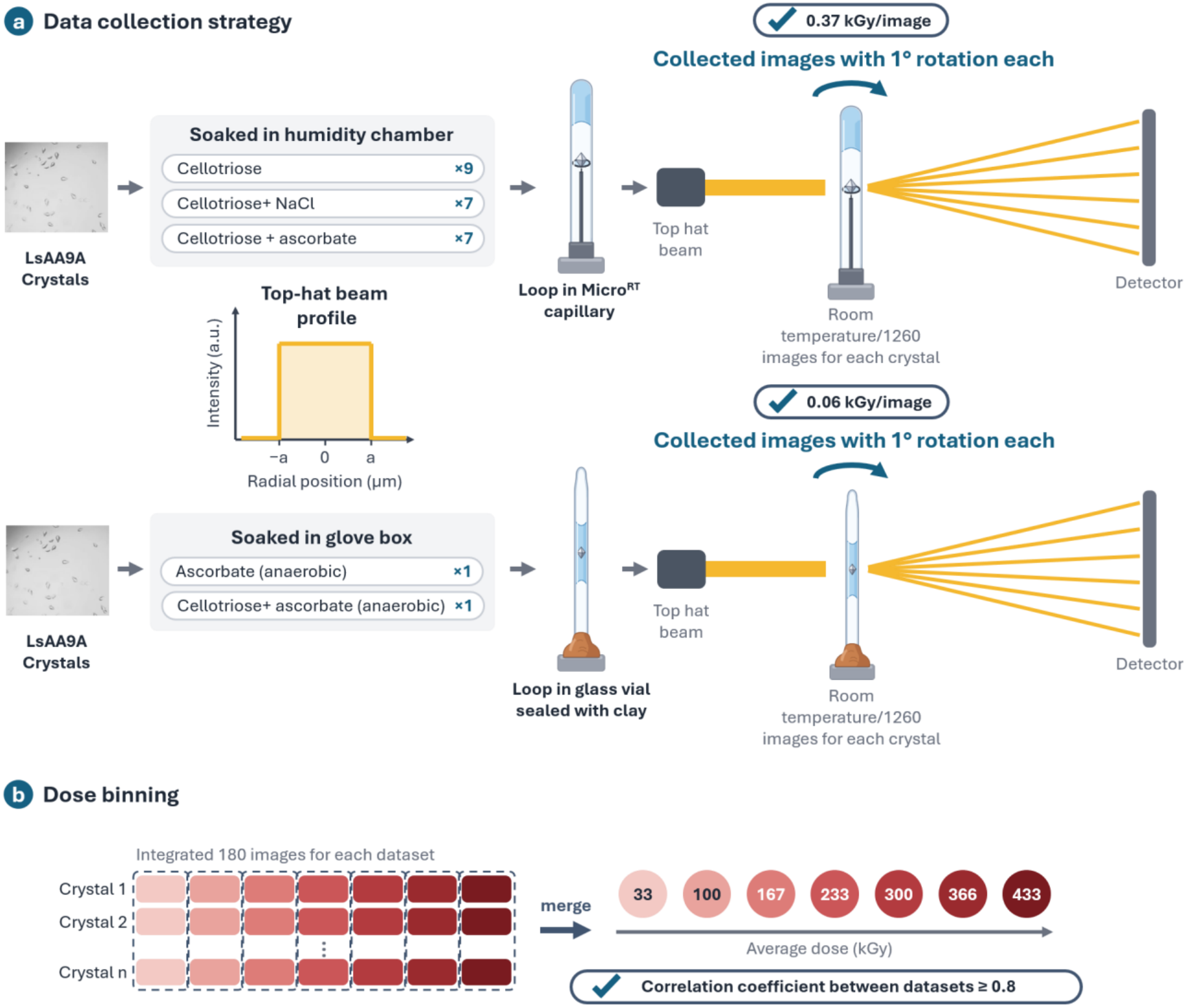
a) Experimental design for soaking conditions and X-ray diffraction measurements of *Ls*AA9A crystals. Multiple crystals per soaking condition were prepared in a humidity chamber and measured individually, except for *Ls*AA9A_Asc_Cell3_anaerobic and *Ls*AA9A_Asc_anaerobic (one crystal each). b) Multi-crystal data processing strategy for the *Ls*AA9A_Cell3, *Ls*AA9A_NaCl_Cell3, and *Ls*AA9A_Asc_Cell3 conditions, further detailed in the Supporting Information.

To investigate Cell3 binding to *Ls*AA9A without the effect of copper reoxidation, a dose-resolved experiment (*Ls*AA9A_Asc_Cell3_anaerobic) was conducted under oxygen-free conditions. In this state, the chemically reduced Cu(I) should not re-oxidize and we expect stable saccharide binding. Indeed, omit m*F*_*o*_-D*F*_*c*_ difference maps calculated reveal clear Cell3 binding persisting from the initial to the later bins, without catalytic turnover (Figure 3a). Real Space Correlation Coefficients (RSCCs) from these maps further indicate that X-ray induced photoreduction added to chemical reduction makes little difference to substrate binding. RSCCs were estimated using PRIVATEER^33^, with Cell3 at full occupancy, after isotropic refinement of the atomic B-factors for Cell3, as explained in the Supporting Information.

**Figure 3.**
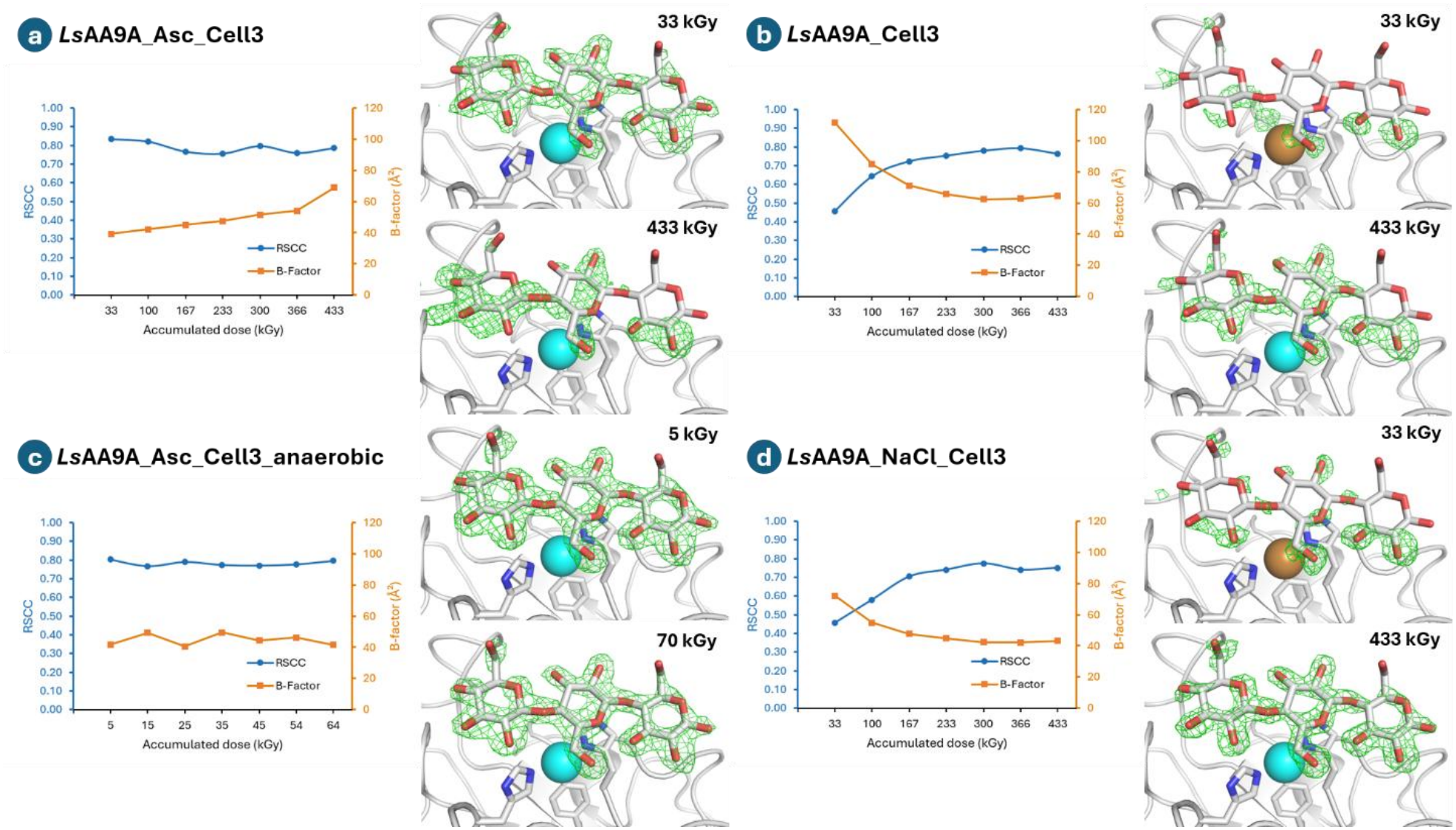
Dose-dependent changes in Cell3 binding to *Ls*AA9A. RSCC values (blue line) and averaged atomic B-factors (orange line) for Cell3 for fully occupied Cell3 are plotted as a function of accumulated dose for *Ls*AA9A_Asc_Cell3_anaerobic (a), *Ls*AA9A_Cell3 (b), *Ls*AA9A_Asc_Cell3 (c), and *Ls*AA9A_NaCl_Cell3 (d). Omit m*F*_*o*_-D*F*_*c*_ difference maps, representative for the lowest-dose bin and highest-dose bin respectively, are shown for each condition as blue mesh. Maps were estimated with PRIVATEER^33^ and are shown at 3σ level.

Next, we examined the dose-resolved series for *Ls*AA9A crystals soaked in Cell3 in the absence (*Ls*AA9A_Cell3) or presence (*Ls*AA9A_Asc_Cell3) of ascorbate. Comparison of omit m*F*_*o*_-D*F*_*c*_ difference maps for the 33 kGy bins between these two conditions clearly reveals that Cell3 does not bind to *Ls*AA9A when copper is predominantly at the Cu(II) state (*Ls*AA9A_Cell3, Figure 3b), while Cell3 binding is favored when the copper ion of the histidine brace is in the chemically reduced Cu(I) state (*Ls*AA9A_Asc_Cell3, Figure 3c). Moreover, progressive, photoreduction-dependent binding emerges by calculation of RSCC for *Ls*AA9A_Cell3 condition based on omit m*F*_*o*_-D*F*_*c*_ difference maps for each bin. In absence of added ascorbate, RSCC values increase from 0.30 in the lowest-dose bin to 0.62 in the highest-dose bin, with parallel decrease in average atomic B-factors (Figure 3b). The gradual build-up of Cell3 density with increasing dose is better visualized in a molecular movie of the omit maps from successive dose bins (Video S1). Since the occupancy of Cell3 is maintained constant in this analysis, these observations provide structural evidence to the notion that the reduced Cu(I) state of *Ls*AA9A exhibits higher affinity for saccharide binding.

When Cl^-^ is present (*Ls*AA9A_NaCl_Cell3), increasing binding of Cell3 is observed similarly to *Ls*AA9A_Cell3 and reflected in the increasing RSCC values across accumulated dose (Figure 3d). However, RSCC value for the first dose bin is higher than for *Ls*AA9A _Cell3 (Figure 3d), consistent with the previous spectroscopic and biochemical studies, that Cl^-^ aids binding to the Cu(II) LPMO, likely by serving as a proxy for the reactive oxygen species at the equatorial position, at the same time inhibiting the reaction^28^. This seems particularly important at room temperature, as comparable chemical conditions at cryo temperatures show clear saccharide binding^30,31^. Thus *in crystallo*, both high chloride and cryo-conditions aid saccharide binding to Cu(II) LsAA9A, chloride (and presumably oxygen species) filling a small cavity created on saccharide binding, as previously noted^24,27^.

Initial analysis of data sets collected under aerobic conditions indicated possible re-oxidation of the Cu(I) to Cu(II) state (see Supplementary Information and Figure S1). Thus, to identify conformational changes solely resulting from Cell3 binding, an unbiased *F*_o_-*F*_o_ difference map was generated using data collected after mounting under anaerobic conditions. The *F*_o_ (Asc_Cell3) - *F*_o_ (Asc) map was generated by subtracting the observed amplitudes of the “unbound” Cu(I) dataset (*Ls*AA9A_Asc_anaerobic_5 kGy) and the “Cell3-bound” Cu(I) dataset (*Ls*AA9A_Asc_Cell3_anaerobic_5 kGy). Details for map calculation are given in Supplementary Information.

Difference map peaks for the *F*_*o*_ (Asc_Cell3) *-F*_*o*_ (Asc) map are highly localized around the Cell3 binding site, as illustrated by a global view of the structure and maps in Figure S2. This concurrently confirms Cell3 binding in agreement with the refined structure of *Ls*AA9A_Asc_Cell3_anaerobic_5kGy (PDB ID: XXXX). Anaerobic conditions should minimize biotic/abiotic production of H_2_O_2_, thus Cell3 is expected to exhibit the highest occupancy among all conditions, and this is reflected in the RSCC values (Figure 3a). Interestingly, in the *F*_*o*_ (Asc_Cell3) *-F*_*o*_ (Asc) map there are no paired positive/negative peaks calculated around the substrate binding residues that could suggest significant conformational changes between the bound and the non-bound state. Positive peaks around Ser77 and Tyr203 might indicate a more dynamic state of these residues, which interact with substrates as shown for previous *Ls*AA9A structures.

However, superposition of the Cu(II) state *Ls*AA9A_1.5kGy (PDB ID: 9TDE)^30,31^ structure along with *Ls*AA9A_Asc_anaerobic_5kGy and *Ls*AA9A_Asc_Cell3_Anaerobic_5kGy structures reveal that side chain of His78 deviates from its original position at the *Ls*AA9A_1.5kGy upon copper reduction already before Cell3 binds on LsAA9A. To quantify the effect of His78 deviation on the angular geometry of the copper site, θ_2_, θ_3_, and θ_T_ angles of the histidine brace, proposed as statistically significant indicators of the planarity loss of the *Ls*AA9A substrate site, were determined (Figure 4d) for the three structures^30,31^. Between *Ls*AA9A_1.5kGy and *Ls*AA9A_Asc_anaerobic_5kGy there is a significant decrease of *θ*_3_ angle value from 175.3° to 159.5° while *θ*_2_ increases from 91.2° to 110.3° (Figure 4d) and *θ*_T_ increases from 3.7 ° to 10.6 ° similarly as in previous studies at cryo-temperatures^30,31^. Binding of Cell3 to the reduced enzyme (*Ls*AA9A_Asc_Cell3_Anaerobic_5kGy), leads to further upward shift of *θ*_2_ and *θ*_T_ and downward shift of *θ*_3_ (Figure 4d). These subtle but consistent changes upon copper reduction suggest that conformational rearrangements, reflected in the angular geometry of the copper site, occur mostly prior to Cell3 binding and predispose the active site for optimal binding. Lastly, different conformations are also noticed for the side chain of Tyr203 between the three structures. Tyr203 is modelled in multiple conformations in several cryo-structures of *Ls*AA9A and is reported to form stacking interactions with cellulosic substrates^24,27^.

**Figure 4.**
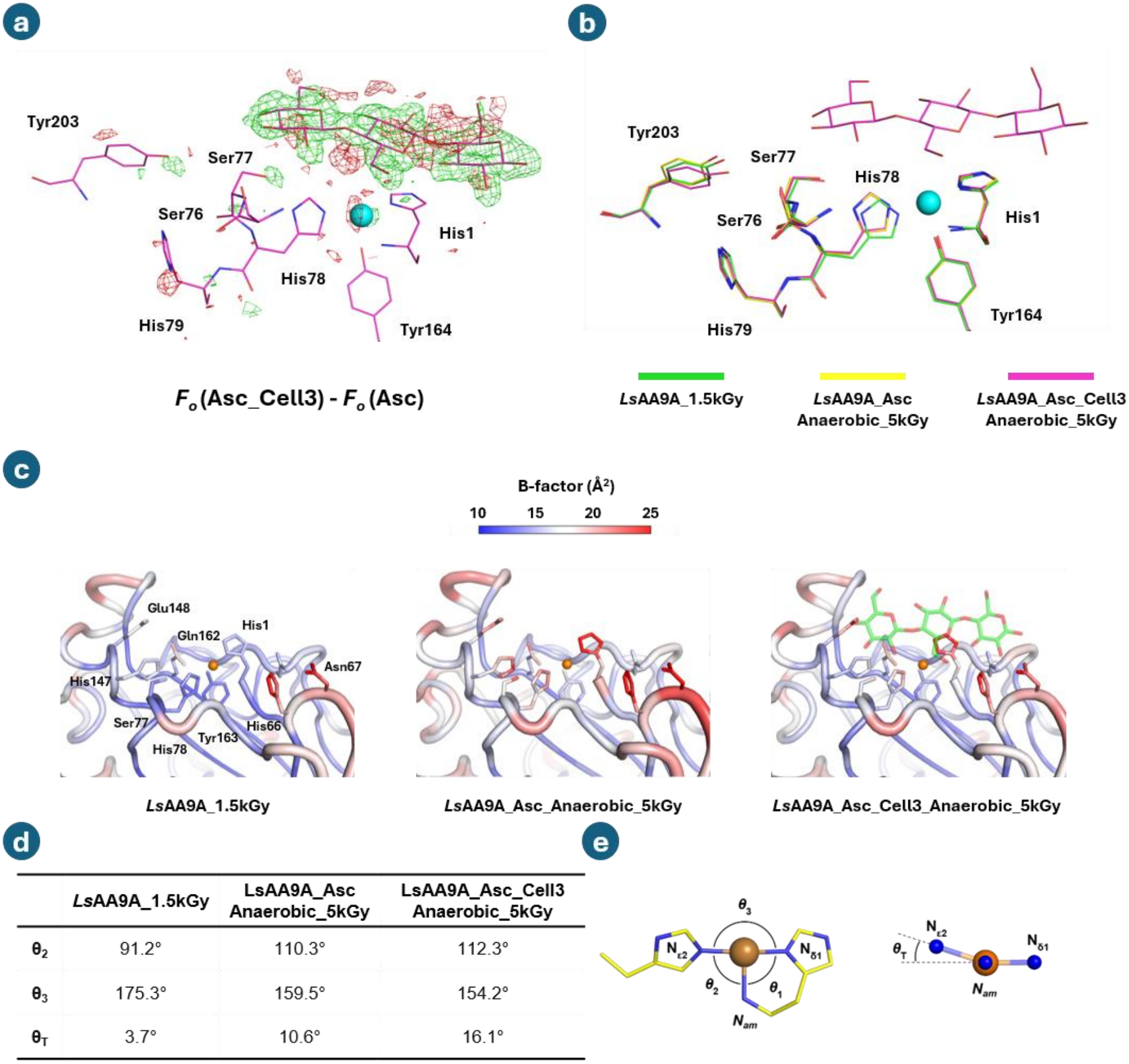
Binding site changes in *Ls*AA9A upon copper reduction and Cell3 binding, revealed by comparison of *Ls*AA9A_1.5kGy, *Ls*AA9A_Asc_Anaerobic_5kGy, and *Ls*AA9A_Asc_Cell3_anaerobic_5kGy structures. a) Binding site of *Ls*AA9A_Asc_Cell3_anaerobic_5_kGy structure. The *F*_o_-*F*_o_ map calculated between *Ls*AA9A_Asc_Cell3_anaerobic_5kGy and *Ls*AA9A_Asc_Anaerobic_5kGy is superposed to the structure. The map is contoured at 3.00 sigma. b) Superposition of refined structures *Ls*AA9A_1.5kGy (green color), *Ls*AA9A_Asc_Anaerobic_5kGy (yellow color), and *Ls*AA9A_Asc_Cell3_anaerobic_5kGy (magenta color) around the substrate binding site. c) Cartoon “putty” representation of the B-factors of residues forming the binding site of Cell3, for the three structures. Tube width and color scale indicate B-factor variation from 10 Å^2^ (blue) to 25 Å^2^ (red). Binding site residues are shown as sticks, copper ion as sphere, and Cell3 as green sticks. d) Table of θ_2,_ θ_3,_ θ_T_ angles describing the angular geometry of the copper site for the three structures. e) Definition of the angles listed in d) provided previously^30,31^.

As Cell3 binding induces only subtle conformational changes, the B-factors of the binding-site residues were also compared across the three *Ls*AA9A structures *Ls*AA9A_1.5kGy, *Ls*AA9A_Asc_Anaerobic_5kGy and *Ls*AA9A_Asc_Cell3_anaerobic_5kGy (average atomic B-factors for protein residues 19.24 Å^2^, 20.64 Å^2^ and 19.92 Å^2^, respectively) to identify changes in the local flexibility of the binding site (Figure 4c). B-factors overall are similar in the three structures, but somewhat more different for residues at the saccharide binding site and first and second copper sphere (His1, His66, Asn67, Ser77, His78, His147, Glu148, Gln162, Phe163), where the values go from 16.24 Å^2^ (± 3.53) in the Cu(II) unbound state to 19.09 Å^2^ (± 4.06) in the Cu(I) state to 17.57 Å^2^ (± 3.04)in the Cu(I) saccharide bound state.

In conclusion, this study provides a clear molecular movie backing up previous biochemical evidence that saccharide binding to LsAA9A and other LPMOs is promoted upon copper reduction. This effect was consistently observed by both X-ray-induced reduction of Cu(II) *in crystallo* and chemical reduction of *Ls*AA9A. His78-mediated changes of key angular parameters of the active site (*θ*_2,_ *θ*_3,_ *θ*_T_), loss of the coordinating axial water and subtle increase in active site dynamics are the major alterations between Cu(II) and Cu(I) states of *Ls*AA9A, These changes can contribute to the increased affinity for saccharide, by pre-organizing the active site towards the best binding conformation and paying the enthalpic cost of water loss ahead of saccharide binding. The observations reported here support a mechanism for which substrate binding is achieved through finely tuned minimal local adjustments of an exceptionally pre-organized active site, rather than larger conformational rearrangements.

## ASSOCIATED CONTENT

### AUTHOR INFORMATION

#### Funding

This work was funded by the EU Interreg Öresund-Kattegat-Skagerrak project ‘Hanseatic Life Science Research Infrastructure Consortium’ (HALRIC) and a Novo Nordisk Fonden grant to LLL (NNF: NNF24OC0096008). Sample delivery and travel to synchrotrons was supported by the Danish Ministry of Higher Education and Science through the instrument center DANSCATT.

## ACKNOWLEDGMENTS

The authors thank the MAX IV Laboratory for access to the MicroMAX beamline through proposal 2024026. MAX IV is a Swedish national research infrastructure supported by Vetenskapsrådet (Swedish Research Council, VR; contract 2018-07152), Vinnova (Swedish Governmental Agency for Innovation Systems; contract 2018-04969), and Formas (contract 2019-02496). Funding for the MicroMAX beamline was provided by the Novo Nordisk Foundation under grant NNF17CC0030666. The authors are grateful to Rune Lorentz Back and Yusuf Theibich for preliminary analysis of LsAA9A crystals at low chloride concentration and to Sara Lind Jónsdóttir Glaser for transporting the samples. CK, ZH and LLL are members of ISBUC (Integrative Structural Biology at the University of Copenhagen, www.isbuc.ku.dk). LLL and JN designed the study. ZH carried out the crystallization experiments, data collection, and data processing with support from JN. CK determined the structures and performed the structural analyses. LLL, ZH, and CK prepared the manuscript with input from JN. All authors reviewed and verified the final content and accept responsibility for the work presented. All authors approved the final version of the manuscript. The authors declare no conflicts of interest.

## DATA AVAILABILITY

Atomic coordinates and structure factors have been deposited in the Protein Data Bank under accession codes 50WF (LsAA9A_Cell3_33kGy), 50WG (LsAA9A_Cell3_433kGy), 50WJ (LsAA9A_NaCl_Cell3_33kGy), 50WK (LsAA9A_NaCl_Cell3_433kGy), 50WF (LsAA9A_Asc_Cell3_33kGy), 50WG (LsAA9A_Asc_Cell3_433kGy), 50WE (LsAA9A_Asc_anaerobic_5kGy), 50WO (LsAA9A_Asc_Cell3_anaerobic_5kGy) and 50WN (LsAA9A_Asc_Cell3_anaerobic_64kGy). Data will be released upon publication.

## Notes

### Competing Interest Statement

The authors have declared no competing interest.

