## Supplementary Material (Text, Figures and Tables) for "Photoreductive triggering of saccharide binding to a Lytic Polysaccharide Monooxygenase"

### Supporting Information

#### Protein expression and crystallization

*Ls*AA9A was produced in *E. coli* and purified as previously described [34]. The initial protein stock was stored in 20 mM sodium acetate at pH 5.5 and 150 mM sodium chloride. Protein sample was buffer-exchanged into 25 mM sodium acetate at pH 5.5 and 20 mM sodium chloride and concentrated to 1.16 mg $mL^{-1}$ using an Amicon Ultra-15 centrifugal filter (3 kDa, Merck Millipore Ltd., Darmstadt, Germany). The protein concentration was determined from the absorbance at 280 nm, measured using a NanoDrop spectrophotometer, and calculated using the theoretical extinction coefficient and molecular weight obtained from the protein sequence using ExPASy ProtParam (citation for ExPASy). To ensure incorporation of copper into the active site, equimolar Cu(II) acetate was added to the protein sample and incubated for 1 h at 4 ℃ prior to crystallization. Protein was crystallized by sitting-drop vapor diffusion method in MRC-Maxi plates (SWISSCI) at room temperature. The reservoir solutions contained 1.2-1.4 M ammonium sulphate and 0.1 M sodium acetate buffer at pH 4.5. 200 mL reservoir solution was added in each well and1 µL protein solution mixed with 1 uL reservoir solution was added in each drop[31].

#### Crystal handling and data collection

Due to their sensitivity to dehydration, *Ls*AA9A crystals for aerobic soaks were handled and soaked in a humidity-controlled chamber (SLEEC, MiTeGen), kept at 97% relative humidity. Each crystal was mounted on a MicroMount™ loop (MiTeGen) and sealed with a MicroRT™ capillary (MiTeGen) filled with 40 uL of reservoir solution to avoid dehydration during data collection. Crystals for anaerobic soaks were soaked and mounted in a glove box with anoxic conditions ($O_2$

< 2 ppm). The crystal was drawn into a glass capillary (Fisher Scientific) and sealed with modeling clay. Approximately 1–2 min was required to mount the crystals before data collection.

Crystal soaking condition and data collection parameters used for dose calculations are presented in Table S1. X-ray diffraction data were collected at the MicroMAX beamline at MAX IV Laboratory, Lund, Sweden. The absorbed dose per image was estimated using RADDOSE-3D web server (https://raddo.se/rd3d/auto.php).

**Table S1:** Data collection parameters for the LsAA9A soaking experiments

| | **Aerobic soaking (humidity chamber)** | | | **Anaerobic soaking (glove box)** | |
| --- | --- | --- | --- | --- | --- |
| **Dataset** | **LsAA9A_Cell3** | **LsAA9A_Asc_Cell3** | **LsAA9A_NaCl_Cell3** | **LsAA9A_Asc_anaerobic** | **LsAA9A_Asc_Cell3_anaerobic** |
| ***Soaking conditions*** | | | | | |
| Soaking details | 0.5 M Cell3 for 5 min | 10 mM ascorbic acid for 5 min followed by 0.5 M Cell3 for 5 min | 0.2 M NaCl for 10 min followed by 0.5 M Cell3 | 10 mM ascorbic acid for 5 min | 10 mM ascorbic acid for 5 min followed by 0.5 M Cell3 for 5 min |
| $O_2$ present during soaking | Yes | Yes | Yes | No | No |
| No. of crystals | 9 | 7 | 7 | 1 | 1 |
| ***Data collection (per image)*** | | | | | |
| Beam energy (keV) | 12.643 | 16.31 | 12.64 | 12.64 | 12.67 |
| Wavelength (Å ) | 0.9806 | 0.7602 | 0.9806 | 0.9806 | 0.9785 |
| Oscillation range ($^O$) | 1.0 | 1.0 | 1.0 | 1.0 | 1.0 |
| Exposure time (s) | 0.005 | 0.01 | 0.005 | 0.005 | 0.05 |
| Beam size (um) | 50 × 50 (circular) | 100 × 100 (circular) | 50 × 50 (circular) | 150 × 150 (rectangular) | 75 × 75 (circular) |
| Flux on crystal (photons/$s^{-1}$) | $2.86 \times 10^{11}$ | $1.08 \times 10^{12}$ | $2.86 \times 10^{11}$ | $4.60 \times 10^{11}$ | $1.2 \times 10^{10}$ |
| Approximate dose per image (kGy) | 0.37 | 0.37 | 0.37 | 0.06 | 0.06 |

#### Multi-crystal data scaling

For dose-resolved analysis, aerobic datasets collected under identical soaking conditions were divided into sequential subsets, each containing 180 images. Subsets 1-180, 181-360, 361-540, 541-720, 721-900, 901-1080, and 1081-1260 images as shown in Figure 2, correspond to representative cumulative absorbed doses of approximately 33, 100, 167, 233, 300, 366, and 433 kGy, respectively. Additional data were collected by extending crystal exposure to accumulate higher X-ray doses. However, these higher-dose data were not included in the dose-resolved analysis, as the increasing radiation damage led to a progressive deterioration in the overall data quality which is previously reported by a room temperature study of *Ls*AA9A “apo” crystals . The dose range was therefore limited to 433 kGy as a compromise between minimizing the effects of radiation damage and retaining a similar resolution cutoff for all bins. Subsets of each dose were merged into bins, combining subsets from 9 datasets of *Ls*AA9A_Cell3, 7 datasets of *Ls*AA9A_NaCl_Cell3, 7 datasets of *Ls*AA9A_Asc_Cell3. Each subset was processed using XDS [35], and the resulting reflection files were subsequently scaled and merged with XSCALE[35]. Each of the lowest-dose bins (1-180 images) from *Ls*AA9A_Cell3, *Ls*AA9A_NaCl_Cell3 and *Ls*AA9A_Asc_Cell3 condition showing the best overall data quality were indexed to $P4_1$ space group and were therefore used as indexing reference for the subsequent bins of the same condition (this is necessary to ensure consistent indexing, since there are two possibilities in $P4_1$). Corresponding bins from different datasets exhibiting pairwise correlation coefficients of approximately 0.8 or higher were selected for subsequent merging, yielding the final high-quality merged bins. Output files for each bin (.hkl format) were converted into .mtz format. Finally, the single *Ls*AA9A_Asc_Cell3_anaerobic dataset was also divided into consecutive 180-image bins and processed using the same procedure described above, which the first 180-images bin used as the index reference.

#### Structure determination and refinement of dose bins

The previously determined saccharide-free structures of *Ls*AA9A_Ec_Cu(II) (PDB ID: 7PYL) and *Ls*AA9A_Ec_Cu(I) (PDB ID: 7PQR), both resolved in $P4_1$ space group, were used as initial isomorphous models for structure determination, since they had consistent indexing with all bins. Prior to refinement, all heteroatoms were removed from the reference PDB models to minimize model bias in the active site. Structures for *Ls*AA9A_Asc_Cell3, *Ls*AA9A_Asc_anaerobic datasets and *Ls*AA9A_Asc_Cell3_anaerobic datasets, for which copper is expected to be predominantly in the Cu(I) state, were solved by direct refinement using PDB model 7PQR, while structures for LsAA9A_Cell3 and LsAA9A_NaCl_Cell3 datasets, for which copper is progressively photoreduced to Cu(I), were refined directly by using PDB model 7PYL. Subsequently, R free sets from 7PQR and 7PYL were used for each case, to maintain the same cross-validation set across all bins. Due to the characteristics of the $P4_1$ space group, which permits two non-equivalent indexing orientations, reindexing was performed where necessary before refinement in CCP4i2, converting the index form hkl to kh-l, to ensure consistent indexing with the reference structures.Reciprocal space refinement was carried out in REFMAC[36] combined with rounds of real space refinement using COOT[37], both implemented in the CCP4i2 suite[38]. At the final stages of refinement, after the addition of all heteroatoms, Cell3 and Cu atoms were occupancy-refined along with each cycle of restrained refinement. Occupancies were refined in REFMAC5 using the additional keyword: occupancy group id <n> chain <chain ID> residue <residue number> occupancy refine ncycle 1.

Nine structures in total were fully refined and deposited in the PDB (Table S2). Protein structure validation was performed by MolProbity[39] and full validation reports generated by the wwPDB validation server. Refinement statistics are also listed in Table S2.

**Table S2:** Data collection and refinement statistics for *Ls*AA9A structures

| | Micromax, MAXIV, Lund;<br>27/08/25<br>LsAA9A_Cell3_33 kGy | Micromax, MAXIV, Lund;<br>27/08/25<br>LsAA9A_Cell3_433 kGy | Micromax, MAXIV, Lund;<br>27/08/25<br>LsAA9A_NaCl_Cell3_33 kGy | Micromax, MAXIV, Lund;<br>27/08/25<br>LsAA9A_NaCl_Cell3_433 kGy | Micromax, MAXIV, Lund;<br>24/02/26<br>LsAA9A_Asc_Cell3_33 kGy | Micromax, MAXIV, Lund;<br>24/02/26<br>LsAA9A_Asc_Cell3_433 kGy | Micromax, MAXIV, Lund;<br>27/08/25<br>LsAA9A_Asc_Cell3_anaerobic_5kGy | Micromax, MAXIV, Lund;<br>27/08/25<br>LsAA9A_Asc_Cell3_anaerobic_64 kGy | Micromax, MAXIV, Lund;<br>21/10/26<br>LsAA9A_Asc_anaerobic_5 kGy |
|---|---|---|---|---|---|---|---|---|---|
| Wavelength [Å] | 0.9806 | 0.9806 | 0.9806 | 0.9806 | 0.9806 | 0.9806 | 0.9806 | 0.9806 | 0. 9784 |
| Space group | P $4_1$ | P $4_1$ | P $4_1$ | P $4_1$ | P $4_1$ | P $4_1$ | *P* $4_1$ | *P* $4_1$ | *P* $4_1$ |
| No. of mols/asymmetric unit | 1 | 1 | 1 | 1 | 1 | 1 | 1 | 1 | 1 |
| Cell parameters | | | | | | | | | |
| (a, b, c) [Å] | 49.68, 49.68, 109.58 | 49.64, 49.64, 109.81 | 49.65, 49.65, 109.58 | 49.58, 49.58, 109.75 | 49.71, 49.71, 109.69 | 49.64, 49.64, 110.19 | 49.57, 49.57, 109.62 | 49.57, 49.57, 109.62 | 49.80, 49.80, 109.73 |
| (α,β,γ) [°] | 90.0, 90.0, 90.0 | 90.0, 90.0, 90.0 | 90.0, 90.0, 90.0 | 90.0, 90.0, 90.0 | 90.0, 90.0, 90.0 | 90.0, 90.0, 90.0 | 90.0, 90.0, 90.0 | 90.0, 90.0, 90.0 | 90.0, 90.0, 90.0 |
| Resolution [Å] | 50.00-1.58<br>(1.63-1.58)* | 50.00-1.86<br>(1.94-1.86)* | 50.00-1.50<br>(1.54-1.50)* | 50.00-1.73<br>(1.73-1.79)* | 50.00-1.50<br>(1.54-1.50)* | 50.00-2.01<br>(2.12-2.01)* | 50.00-1.70<br>(1.74-1.70)* | 50.00-1.82<br>(1.85-1.82)* | 50.00-1.82<br>(1.85-1.82)* |
| Completeness [%] | 100.0 (100.0) | 99.9 (99.9) | 100.0 (99.8) | 100.0 (99.9) | 100.0 (100.0) | 99.6 (100.0) | 99.3 (99.4) | 99.8 (100.0) | 100.0 (100.0) |

| | | | | | | | | | |
|---|---|---|---|---|---|---|---|---|---|
| $R_{meas}$ [%] | 24.7 (123.6) | 52.3 (159.1) | 20.0 (107.3) | 37.7 (166.6) | 13.1 (65.5) | 133.0 (433.5) | 20.5 (110.2) | 20.3 (66.4) | 32.8 (171.8) |
| I/ σ (I) | 9.15 (1.27) | 5.38 (1.23) | 11.78 (1.35) | 8.18 (1.21) | 14.34 (4.37) | 3.94 (1.16) | 5.88 (1.52) | 6.06 (2.78) | 4.2 (1.1) |
| $CC_{1/2}$ [%] | 99.8 (66.1) | 99.5 (78.4) | 99.8 (68.5) | 99.6 (76.3) | 99.8 (92.9) | 98.0 (42.6) | 99.3 (62.5) | 99.43(83.8) | 97.3 (56.9) |
| Observed reflections | 2086938 (121890) | 2083979 (137349) | 1823431 (72324) | 1820484 (130372) | 1399629 (96378) | 1349477 (79740) | 223609 (35069) | 225594 (34623) | 157933 (9636) |
| Unique reflections | 83711 (5910) | 83592 (4972) | 83595 (6169) | 83531 (5363) | 84020 (6126) | 84215 (4606) | 34454 (5237) | 32733 (4890) | 23984 (1449) |
| Redundancy | 24.9 (20.6) | 24.9 (27.6) | 21.8 (11.7) | 21.8 (24.3) | 16.7 (15.7) | 16.0 (17.3) | 6.5 (6.7) | 6.9 (7.1) | 6.6 (6.7) |
| $R_{work}$ [%] | 0.151 | 0.149 | 0.144 | 0.141 | 0.132 | 0.148 | 0.148 | 0.136 | 0.145 |
| $R_{free}$ [%] | 0.166 | 0.173 | 0.158 | 0.161 | 0.144 | 0.184 | 0.165 | 0.157 | 0.173 |
| RMSD | | | | | | | | | |
| Bond lengths [Å] | 0.0115 | 0.0096 | 0.0116 | 0.0105 | 0.0126 | 0.0101 | 0.0091 | 0.0095 | 0.0098 |
| Bond Angles [°] | 1.822 | 1.644 | 1.780 | 1.717 | 1.813 | 1.826 | 1.649 | 1.612 | 1.673 |
| Ramachandran Statistics [#][%] | | | | | | | | | |
| Favored | 90.21 | 90.64 | 91.91 | 91.49 | 92.34 | 91.06 | 91.91 | 91.91 | 90.64 |
| Allowed | 7.23 | 6.38 | 6.38 | 5.53 | 5.53 | 6.38 | 5.96 | 5.53 | 6.38 |
| Outlier | 1.70 | 2.13 | 0.85 | 2.13 | 1.28 | 1.70 | 1.28 | 1.70 | 2.13 |

#### RSCC estimation with PRIVATEER

Real space correlation coefficient (RSCC) is used to estimate the agreement between a ligand density map calculated directly from a structural model against an electron density map estimated from experimental data[40]. RSCC provides a measure of the quality of fit of a ligand within an electron density map, with higher values indicating optimal fit. RSCC values above 0.8 are generally considered indicative of an acceptable fit between the model and the experimental density[41,42]. RSCC values for Cell3 were estimated using PRIVATEER[33], which is generally used to estimate the validity of glycan chains modelled in protein structures. PRIVATEER generates an omit $mF_o - DF_c$ electron density map from experimental data that is correlated to a density map derived from the refined atomic model over a mask, to estimate the RSCC value of glucans.

Prior to RSCC estimation, each structure was submitted to one round of restrained refinement, setting a resolution cutoff at 1.94 Å for all bins, so as to generate comparable electron density maps. In contrast with the refinement steps followed for the deposited structures, Cell3 atoms were refined at full occupancy, and their atomic B-factors were also refined isotropically, prior to RSCC estimation. Therefore, variations in Cell3 occupancy are reflected in RSCC and average B-factors reported in Figure 3.

#### Difference Fo-Fo map calculation

Difference electron density maps ($F_o–F_o$) were calculated using phenix.fobs_minus_fobs_map implemented in Phenix suite[43] to compare electron density maps of data derived from anaerobic soaking conditions. For the estimation, merged structure factor amplitudes (FP) and their associated uncertainties (SIGFP) of each dataset were used. FPs and SIGFPs from *Ls*AA9A_Asc_anaerobic_5kGy bin were used as the “unbound” state, as Cell3 was not included in the soaking solution (PDB ID:XXXX), and FPs and SIGFPs from *Ls*AA9A_Asc_Cell3_anaerobic_5kGy dataset was used as the “bound” state. Experimental phase information (PHIC) and figures of merit (FOM) were derived from the *Ls*AA9A_Asc_anaerobic_5kGy structure so as to enable unbiased map calculation. High-resolution limit was set to 1.82 Å and low-resolution limit was set to 45.00 Å, for map calculation. Output .mtz maps were converted into .cpp4 files using phenix.mtz2map also provided in Phenix. Maps were visualized and presented using PyMOL [*The PyMOL Molecular Graphics System; Version 3.1.5.1; Schrödinger, LLC*].

To identify conformational changes solely resulting from Cell3 binding, an unbiased $F_o$ (Asc_Cell3) - $F_o$ (Asc) map was originally calculated by subtracting the “unbound” Cu(I) dataset (*Ls*AA9A_Asc_33kGy) from the “Cell3-bound” Cu(I) dataset (*Ls*AA9A_Asc_Cell3_33kGy). Interestingly, the aerobic *Ls*AA9A_Asc dataset displayed difference density peaks matching the axial and equatorial water ligands within coordination distance to the copper atom (Figure S1b), an indicator for the Cu(II) state in cryo-structures. Thus, although Cell3 can still bind to the ascorbate-reduced enzyme under these conditions, copper atoms in *Ls*AA9A crystals are likely in a mixed Cu(I)/Cu(II) state. Therefore, we resorted to anaerobic datasets to minimize copper reoxidation (Figure S1c), thereby ensuring a clean comparison between the reduced copper states of the two structures. Consequently, any observed differences can be directly attributed to Cell3 binding on the reduced enzyme.

dose_series_FoFc.mp4

**Video S1**: Overview of progressive Cell3 binding showing with successive map visualization starting from 33kGy to 400 kGy. Omit m$F_o$-D$F_c$ difference maps were calculate using the FPs from the merged datasets and the phases from a *Ls*AA9A model without Cell3. Maps are contoured at sigma level 2.5. Video was generated using PyMOL [*The PyMOL Molecular Graphics System; Version 3.1.5.1; Schrödinger, LLC*].

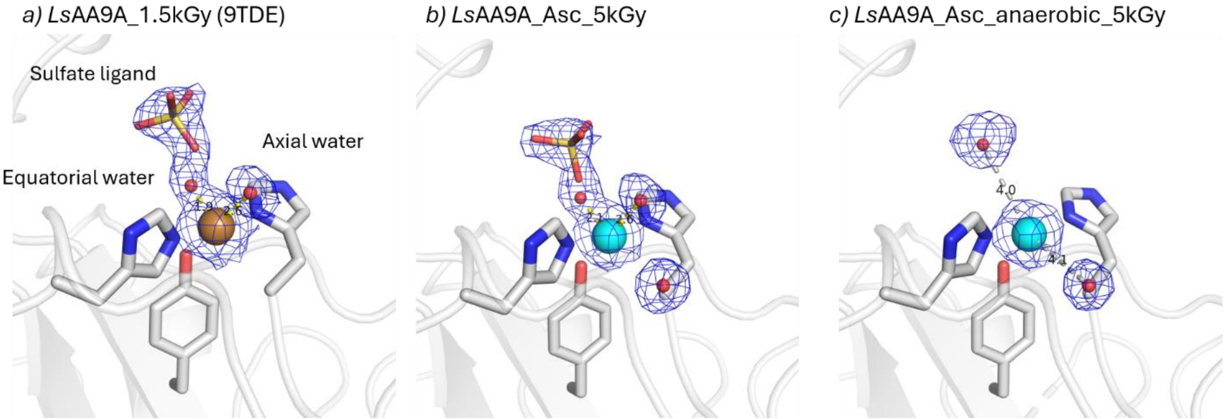


**Figure S1:** LsAA9A copper site under different oxidation states. a) Copper site of *Ls*AA9A collected with an average dose of 1.5 kGy, where the copper ion is mostly in the Cu(II) state. Cu(II) ion is shown as a brown sphere, the histidine brace residues and the sulfate ions as sticks and the coordinated waters as red spheres. Axial and equatorial waters are characteristic of the Cu(II) state. b) Copper site of *Ls*AA9A_Asc collected with an average dose of 5 kGy. Chemically reduced Cu(I) ion is shown as a cyan sphere, the histidine brace residues and the sulfate ions as sticks and the coordinated waters as red spheres. Although copper is expected to be in the Cu(I) state axial and equatorial waters are still present, indicating a mixed Cu(II), Cu(I) state. c) Copper site of *Ls*AA9A_Asc_anaerobic collected with an average dose of 5 kGy. Chemically reduced

Cu(I) ion is shown as a cyan sphere. In an anoxic environment, coordinated waters are displaced and not coordinated to Cu(I).

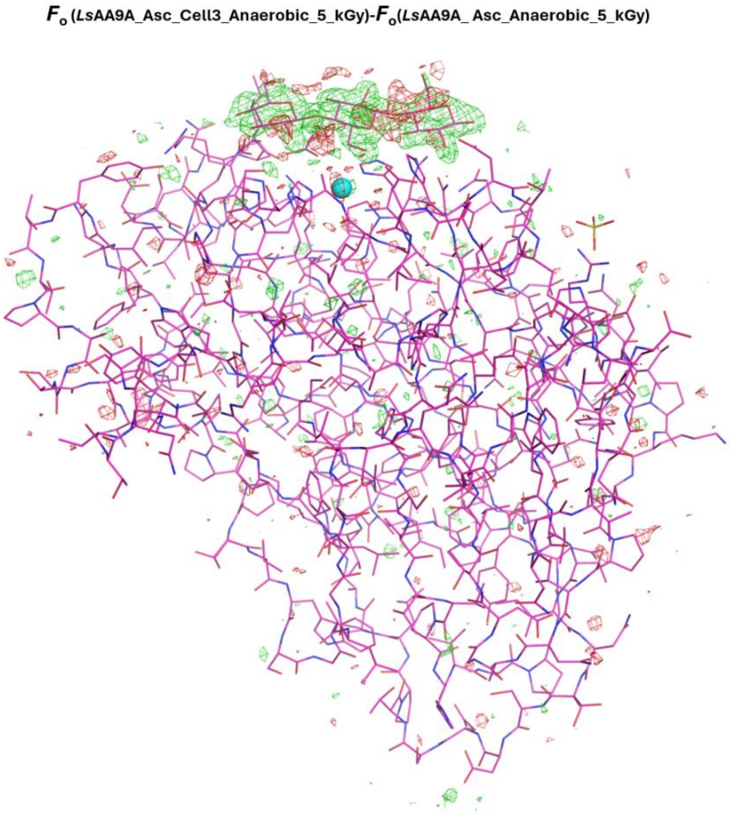


**Figure S2** a) $F_o$-$F_o$ difference map calculated by subtracting *Ls*AA9A_Asc_anaerobic_5_kGy dataset from *Ls*AA9A_Asc_Cell3_anaerobic_5_kGy superposed over *Ls*AA9A_Asc_Cell3_anaerobic_5_kGy refined structure.
